# Spontaneously induced prophages and extrachromosomal DNA elements are pervasive in acetogenic bacteria

**DOI:** 10.64898/2026.12.22.776216

**Authors:** Donat Crippa, Taylor Priest, Tim Böer, Lara Homann, Anja Poehlein, Marie C. Schoelmerich

## Abstract

Acetogenic bacteria (acetogens) are a taxonomically diverse group of anaerobic bacteria that use the Wood-Ljungdahl pathway (WLP) to reduce carbon dioxide, mainly to acetate, and conserve energy by a chemiosmotic mechanism. Although their biochemistry and biotechnological potential have been extensively studied, little is known about the phages and extrachromosomal DNA elements (ecDNA) that associate with them. Here, we analyzed the composition and spontaneous induction of prophages and ecDNA elements in the 111 acetogen isolates sequenced to date through computational prediction, particle-protected DNA sequencing of *Acetobacterium woodii*, *Clostridium ljungdahlii*, *Clostridium autoethanogenum* and *Sporomusa ovata* and read-level analysis of publicly available sequencing datasets from 55 of the isolates. We found that prophages were significantly more numerous among mesophilic isolates, commonly carried toxin-antitoxin and defense systems, and were often spontaneously induced in isolate cultures. In one *C. ljungdahlii* prophage, we detected signatures of lateral transduction spanning 200-300 kbp of adjacent chromosome. Plasmids and unclassified ecDNA elements were similarly widespread, with many of them excising from the chromosome and encoding a diverse array of cargo genes. Among them was a 68-kbp element in *S. ovata* and a conserved plasmid in seven *Terrisporobacter* isolates that carried the complete selenocysteine recoding machinery together with a Sec-dependent Stickland fermentation module. These findings indicate that acetogen genomes are far more dynamic than their reference assemblies suggest, and that their ecDNA elements have the potential to contribute to metabolic adaptability and genetic engineering approaches in acetogens.

**Importance:** Acetogenic bacteria are important players in carbon cycling in oxygen-free environments, where they reduce carbon dioxide to acetate, and are valuable biocatalysts that convert industrial waste gases into acetate and other chemicals. Work on these bacteria has focused on their metabolism and their biotechnological potential, while the phages and other extrachromosomal DNA they carry have been almost entirely overlooked. We show that spontaneously induced prophages and circular extrachromosomal elements, some carrying complete metabolic modules, are widespread in standard laboratory cultures. As these conditionally excise from the chromosome and vary in copy number they represent both a hidden source of genomic variation and an untapped source of replicons. Characterizing this variation beyond the reference sequence is essential for understanding the adaptive capacity of acetogens and for harnessing their full potential in genetic engineering and industrial fermentation.

## Introduction

Acetogenic bacteria (acetogens) are strictly anaerobic bacteria united by their use of the Wood-Ljungdahl pathway (WLP), also called the reductive acetyl-CoA pathway, to reduce two molecules of CO_2_ (or CO) to acetyl-CoA, which most acetogens then further convert to acetate (1, 2). The WLP is the most energy-efficient CO_2_ fixation pathway known, and during chemolithoautotrophic growth on H_2_ or CO as electron donors, energy is conserved exclusively by chemiosmotic mechanisms (3, 4). In addition to autotrophic growth, acetogens couple the WLP to catabolic pathways that enable them to grow on sugars, alcohols, methylated compounds and organic acids (5–7). This metabolic versatility positions acetogens as central mediators of anaerobic carbon turnover in natural ecosystems (8, 5, 9), where they compete with hydrogenotrophic methanogens for H_2_ and CO_2_ (10), and attractive biocatalysts for industrial gas fermentation (11). Yet while acetogens have been studied extensively as metabolic and biotechnological models, the prophages and extrachromosomal DNA elements (ecDNA) associated with them remain largely uncharacterized, although such elements shape evolution (12), provide tools for genetic engineering (13, 14) and can influence the phenotypes of the strains used in fermentation (15, 16).

Acetogenesis is distributed across distantly related bacterial lineages but is restricted to particular members within them (6). This uneven distribution suggests a complex evolutionary history, shaped by vertical inheritance, differential gene loss and horizontal gene transfer (HGT) (17, 18). As mobile genetic elements are the primary vehicles of HGT, they are likely to have shaped acetogen genomes and the metabolic capacities they encode. This was recently exemplified in the thermophilic acetogen *Thermoanaerobacter kivui* through the discovery of a megatransposon carrying a substantial part of the WLP locus (19) that drove adaption to growth on carbon monoxide (20, 19). This demonstrates the mobilization of an entire metabolic module. More recently, reports of additional prophages and ecDNA in acetogens have begun to emerge (21–24), but they have largely been restricted to individual isolates. Therefore, a broader perspective is lacking on which elements acetogens carry, to what extent they are active in laboratory cultures, and what cargo they encode.

To address this gap, we analyzed the distribution, diversity and activity of prophages and ecDNA elements in the 111 acetogens isolated and sequenced to date. We combined computational predictions of prophages and plasmids with particle-protected DNA sequencing of four model isolates and read analysis of publicly available sequencing datasets from 55 of these isolates. This recovered a diverse range of induced prophages, plasmids and other ecDNA elements carrying a broad repertoire of cargo genes, ranging from defense systems to a selenocysteine (Sec)-dependent Stickland fermentation module. Together, these results indicate that acetogen genomes are far more dynamic than their reference assemblies suggest, and that the ecDNA elements associated with them hold the potential to transfer entire metabolic capacities between acetogens.

## Results

### Prophages and plasmids are prevalent among isolated acetogens

We compiled the reference genomes of all 111 acetogens isolated and sequenced up to July 2025 (6), spanning 24 taxonomic families from distantly related lineages (Fig. 1, Dataset S1). Optimal growth temperatures range from 20 to 70 °C, comprising 71 mesophiles (20-45 °C) and 40 thermophiles (46-70 °C), and optimal pH values range from 5.0 to 9.7, reported for 67 of the isolates. Most isolates were obtained from animal intestines, followed by freshwater sediments, anaerobic digesters and hot springs; 80 were classified as free-living and 29 as host-associated, with two unassigned.

**Fig. 1.**
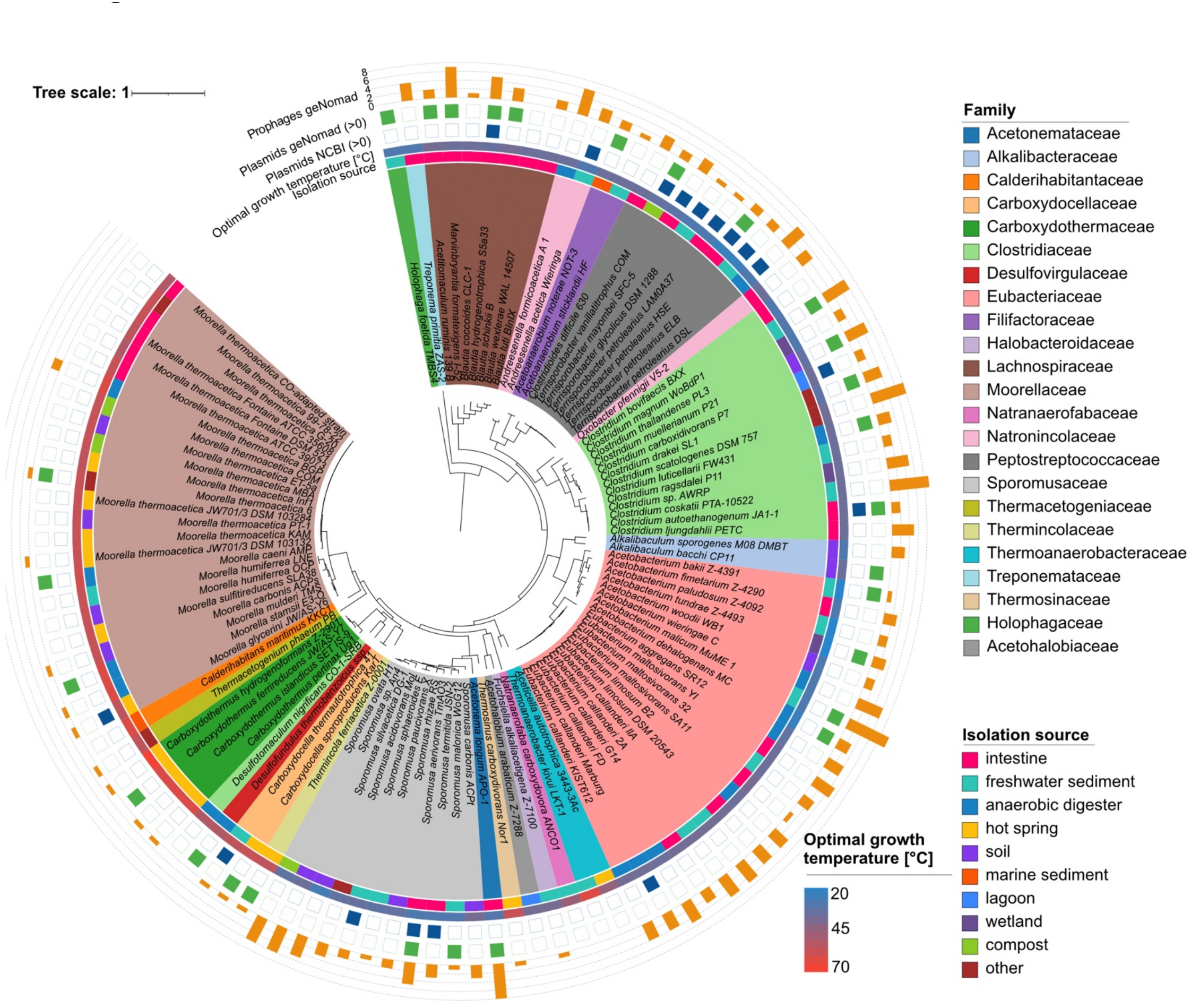
Prophage and plasmid predictions in 111 isolated acetogens. Maximum-likelihood phylogeny of all isolated and sequenced acetogens, inferred from a concatenated alignment of 74 single-copy bacterial marker genes and rooted on *Escherichia coli* K12 (NZ_CP097881). Background shading of tip labels are coloured by taxonomic family. Rings are ordered from the inside out: (i) isolation source, (ii) optimal growth temperature, (iii) blue squares depict plasmids deposited on NCBI, (iv) green squares depict scaffolds predicted to be plasmids by geNomad, (v) orange bar chart shows number of prophages predicted by geNomad per isolate (scale 0-10).

To identify prophages and plasmids within the isolate assemblies, we assessed the agreement among prediction tools (see Materials and Methods, Fig. S1) and retained geNomad predictions for downstream analysis. We identified 252 prophages in 80 of the 111 acetogen isolates (72%), with a maximum of ten prophages per genome, and 51 candidate plasmid scaffolds in 28 isolates (25%). An additional 18 plasmids in twelve isolates, which had already been deposited as plasmids on NCBI but were not recovered by geNomad, were also included as candidate plasmids (Fig. 1, Dataset S2). The predicted prophage lengths spanned 1 to 172 kbp (median 37.2 kbp, 94% between 5 and 100 kbp), while plasmids deposited on NCBI spanned 5 to 131 kbp (median 21.3 kbp) and those predicted by geNomad spanned 3 to 82 kbp (median 7.5 kbp) (Fig. S3).

We next investigated whether the variation in the number of prophages or plasmids per isolate reflected genomic or physiological features (GC content, thermal niche, lifestyle, CRISPR spacer count). In a generalized linear mixed model (GLMM) with a negative binomial distribution, thermal niche was the only significant predictor (p = 1.21 × 10^-8^, two-sided; Fig. S2, Table S1). Two non-exclusive explanations are that higher growth temperatures favor the lytic over the lysogenic cycle (25–27) and that the higher degree of genome streamlining in thermophiles (28), selects against carrying prophages.

### Prophages are diverse in sequence and gene content

We first clustered the 252 prophages into viral operational taxonomic units (vOTUs) at 85% coverage and 95% average nucleotide identity (29) (Dataset S3). They fell into 231 distinct vOTUs, suggesting little redundancy between them. Most of the 21 multi-member vOTUs comprised prophages from the same host species within *Eubacterium*, as well as prophage pairs from *Sporomusa* spp. and from *Clostridium ljungdahlii* and *Clostridium autoethanogenum.* Each such cluster may represent either a single ancestral prophage inherited vertically or two independent infections by similar phages (30).

To compare the vOTUs on a broader evolutionary scale, we created a gene-sharing network with vConTACT2 (31) (Dataset S4). Of the 231 vOTUs, 190 were placed in a confined region adjacent to RefSeq clusters of the *Siphoviridae* and *Myoviridae*, alongside thirteen regions comprising mostly acetogen vOTUs (Fig. 2). In total, 112 vOTUs (48%) fell into 38 distinct clusters (Fig. S4), most of which showed species- or genus-level coherence of their hosts, suggesting host-specific specialization of gene content. Seven clusters spanned multiple genera, reflecting shared prophage gene content across broader host taxa. In addition, eight of the clusters (encompassing 24 vOTUs) also contained RefSeq viruses (Fig. S4), placing these in the *Siphoviridae*-like (n = 14) and *Myoviridae*-like (n = 10) morphotypes within the class *Caudoviricetes*. Consistent with this, geNomad assigned 251 of 252 prophages to the *Caudoviricetes*.

**Fig. 2.**
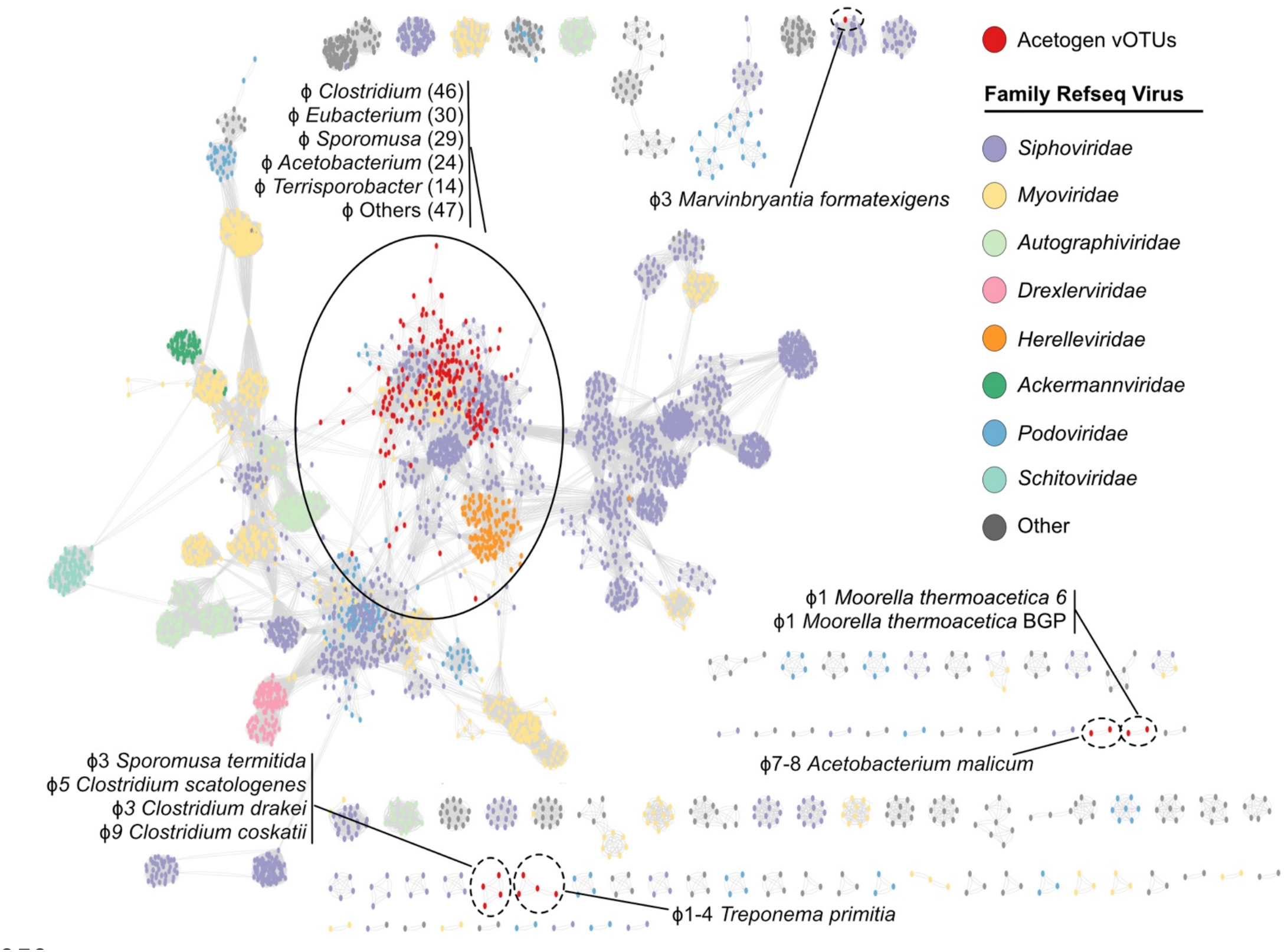
Gene-sharing network of predicted acetogen vOTUs and RefSeq phages. Nodes represent viral genomes which are placed closer together with greater gene content similarity. Acetogen vOTUs are shown in red and Refseq genomes are coloured by taxonomic family. The solid ellipse marks the region in which most acetogen prophages fall. Dashed circles mark the thirteen acetogen vOTUs placed outside this region, labelled with prophage number and host. The network was constructed using vContact2 (31) and visualized with Cytoscape (95). Prophage numbering is per host isolate, as in Fig. 4. RefSeq Viral release v.211.

Acetogen prophages are therefore diverse in both nucleotide sequence and gene content, and the host-coherent clustering of most of them is consistent with host-specific adaptation.

### CRISPR spacers reveal past infections by prophages and plasmids within host genera

To infer whether the predicted prophages and plasmids have been transferred between acetogens in the past, we searched for CRISPR-Cas systems in the isolate genomes and the targets of their spacers (Dataset S5). Using CRISPRCasFinder, we identified at least one complete CRISPR-Cas system in 78 out of 111 acetogens, with Class 1 Subtype I-B (n = 71 in 60 isolates) and I-C (30 in 27 isolates) being the most frequent types observed (Fig. 3). Additionally, we identified 9,306 CRISPR spacers from 556 arrays.

**Fig. 3.**
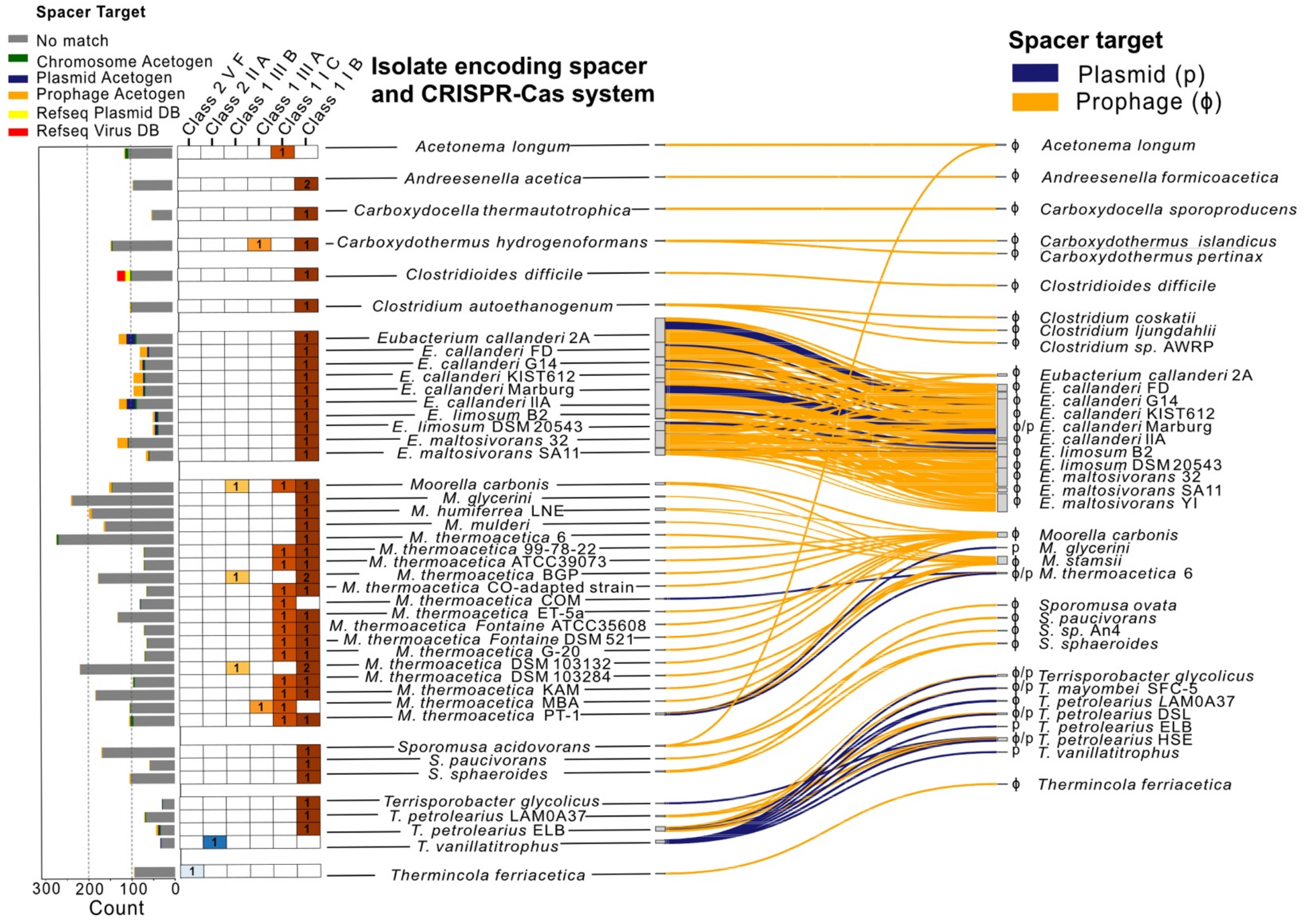
CRISPR spacer targeting of prophages and plasmids between isolates. Stacked bar chart of CRISPR spacers per isolate, classified by target: no match, acetogen chromosome, acetogen plasmid, acetogen prophage, NCBI RefSeq plasmid or virus database (left). Heat map of CRISPR-Cas systems encoded by each isolate, with one column per subtype (left middle). Sankey plot showing the isolate encoding the spacer on the left and the isolate encoding the corresponding protospacer on the right. Ribbons are coloured by target type: prophage protospacers in orange, plasmid protospacers in dark blue. Targets on the right are marked ϕ for prophage and p for plasmid, ϕ/p denotes isolates carrying both. Rows in all three panels follow the same isolate order and are grouped by genus. Only isolates with at least one confident spacer hit against an acetogenic prophage or plasmid are shown; see Dataset S5 for the full set.

We searched for the targets of the CRISPR spacers in the predicted prophages and plasmids from the acetogen collection as well as in virus and plasmid genomes in reference databases (RefSeq) using BLAST. This yielded 464 confident hits (5%) (see Materials and Methods). Of these, only 30 spacers matched RefSeq viruses and plasmids, 29 of which were spacers encoded by *Clostridioides difficile* (Fig. 3), likely reflecting the overrepresentation of clinically relevant strains in current databases. The remaining spacer matches were within the acetogen collection: 222 spacers targeting 50 prophages and 78 spacers targeting 12 plasmids in total (Fig. 3). In all but one case, spacer and target were carried by isolates of the same genus (Fig. 3). However, spacers could only be matched to elements within this collection, so this pattern may partly reflect its taxonomic composition rather than host range alone. While most elements were targeted by only a few spacers, 18 had more than 10 spacer matches, including prophages of *Eubacterium* sp. and *Moorella stamsii*.

As some elements may be missed by bioinformatic tools, we also searched the spacers against the chromosomes of the acetogens themselves. This yielded 134 hits, 129 (96%) of which involved isolate pairs of the same genus (Fig. S5). Further examining the chromosomal regions surrounding these hits (±10 kbp window), we observed a 1.4-fold enrichment in marker genes of mobile genetic elements (MGEs) compared to a randomly generated set of spacers in the same acetogen isolates (one-sided permutation test, *p* = 0.004; see Materials and Methods). These matches may therefore reflect as-yet-unidentified integrative MGEs transfers between acetogens of the same genus.

CRISPR spacers therefore record past encounters between acetogens and extensive transfer of their prophages, plasmids, and likely other integrative MGEs, predominantly within the same genus. The identified protospacers together with their adjacent 10-nt sequences (Dataset S5) could provide a valuable resource for identifying candidate protospacer-adjacent motifs (PAMs) for future CRISPR-mediated genetic engineering, especially given that spacer matches to RefSeq databases were rare.

### Particle-protected DNA sequencing uncovers spontaneously induced prophages in model acetogens under laboratory conditions

Having identified a diverse pool of prophages and signatures of past infections in acetogen isolates, we next asked whether these prophages are active under standard laboratory growth conditions. We therefore subjected four industrially relevant model acetogens (*Acetobacterium woodii, C. ljungdahlii, C. autoethanogenum and Sporomusa ovata*) to whole-genome sequencing of particle-protected DNA (PP-DNA-seq), using one culture per isolate and no inducing agent. Six of 15 predicted prophage regions showed an increase in normalized read coverage (counts per million, CPM), more than five-fold above the chromosomal background (Fig. 4A). In *S. ovata*, phage particle formation was further confirmed using transmission electron microscopy (TEM) (Fig. 4B).

**Fig. 4.**
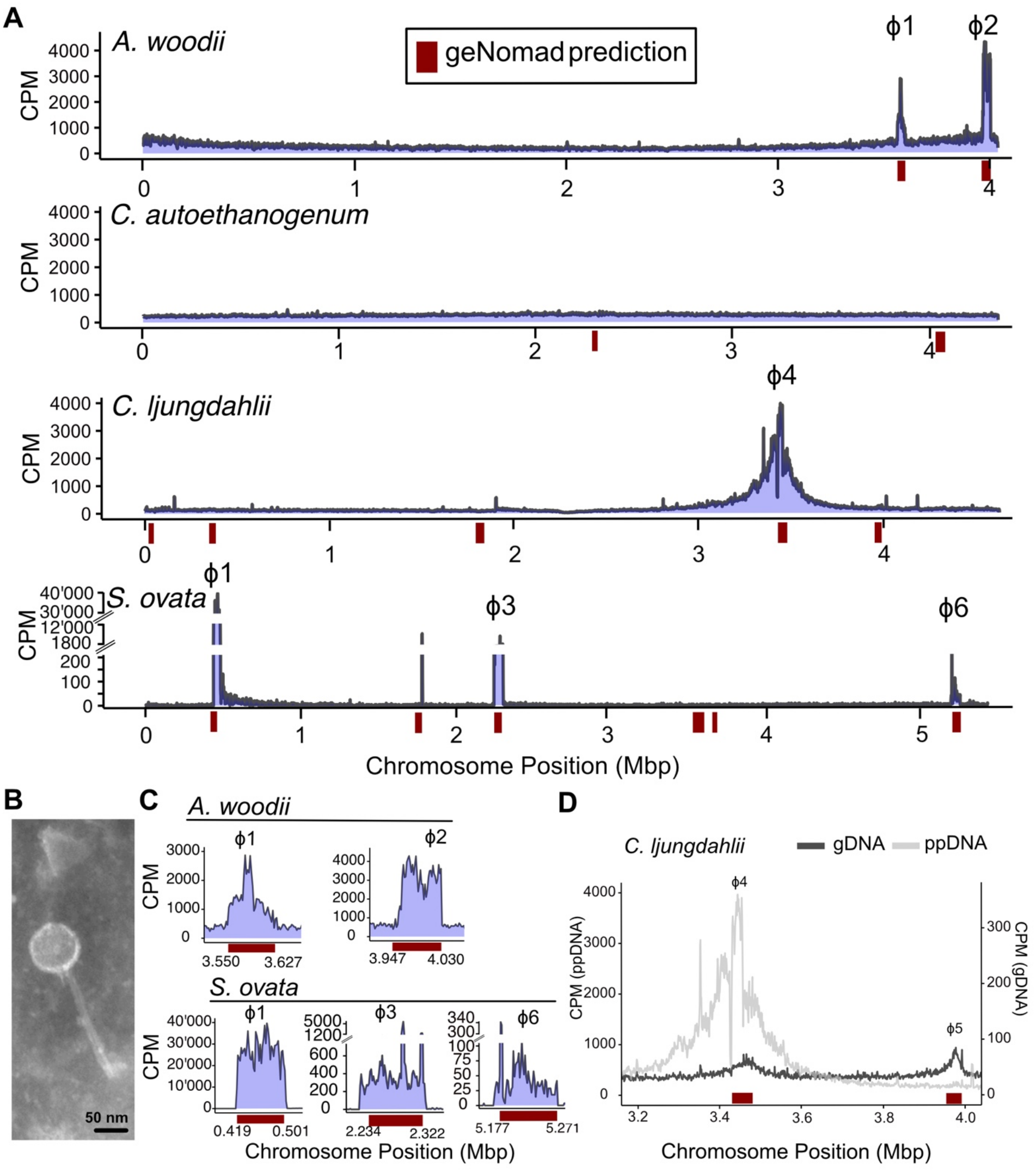
Spontaneously induced prophages detected through particle-protected DNA sequencing. **A.** Particle-protected DNA sequencing (PP-DNA-seq) read coverage, normalized as counts per million (CPM) across the chromosomes of *Acetobacterium woodii, Clostridium autoethanogenum, Clostridium ljungdahlii* and *Sporomusa ovata* grown under standard laboratory conditions (one culture per isolate). Dark red bars below each trace mark geNomad-predicted prophages and ϕ labels denote regions with coverage more than five-fold above the chromosomal background. **B.** Transmission electron micrograph (TEM) of a phage particle isolated from a *S. ovata* culture. **C.** Zoomed in coverage profiles of the five regions in *A. woodii* and *S. ovata* showing a discrete coverage plateau. **D.** PP-DNA-seq (light grey, left axis) and genomic DNA whole-genome sequencing (dark grey, right axis) coverage across prophage regions ϕ4 and ϕ5 in *C. ljungdahlii*, from the same biological sample. Both regions show coverage decaying bidirectionally from a central maximum, indicative of lateral transduction.

Coverage differed markedly between prophages of the same isolate. In *S. ovata*, coverage of ϕ1 exceeded that of ϕ3 and ϕ6 by 51- and 523-fold, respectively, and in *A. woodii*, ϕ2 exceeded ϕ1 twofold (Fig. 4C), even though these prophages share high amino acid similarity in their recombinases, structural phage proteins, and transcriptional regulators (Fig. S6). Particle production therefore varies between prophages of the same host, a variation previously linked to lysis kinetics (32), integration site (33) and induction triggers (34) in other bacteria.

Next, we determined the precise integration boundaries of the induced prophages (see Materials and Methods; Fig. S7) and found that they deviated considerably from geNomad predictions by a median of 1.4 kbp and up to 7.8 kbp (Fig. 4C). Prophage ϕ4 in *C. ljungdahlii* was the only prophage where genome boundaries could not be determined and coverage did not form a distinct plateau but instead peaked mid-region and decayed bidirectionally, remaining above twofold across 200-300 kbp of flanking chromosome (Fig. 4D). This is the characteristic coverage profile of phages capable of lateral transduction (35–38, 26), suggesting that this prophage could mobilize large chromosomal regions via lateral transduction.

Genomic DNA (gDNA) sequencing of the same biological sample reproduced the *C. ljungdahlii* ϕ4 profile (1.8-fold) (Fig. 4D) and additionally revealed ϕ5 at similarly elevated relative read coverage (2.0-fold) and with the same coverage profile as ϕ4, although ϕ5 was not detected in the PP-DNA. It may therefore depend on a helper phage for packaging or was at an earlier stage of the lytic cycle. However, the observation that induced prophages can be detected from gDNA data alone motivated us to search for such signals in public gDNA datasets from other acetogenic isolates.

### Acetogen isolates harbor diverse and dynamic circular ecDNA elements

To assess how common spontaneous induction is among isolated acetogens, we leveraged the raw sequencing reads of all WGS datasets of acetogen isolates in the Sequence Read Archive (SRA) to search for signals of circularity. Specifically, we used the mVIRs tool (39), which maps reads to the genome and identifies circular DNA sequences based on the accumulation of clipped reads and outward-oriented read pairs. After filtering (see Materials and Methods), 93 datasets from 55 isolates yielded 174 unique circular extrachromosomal DNA elements (Dataset S6).

We then developed a computational validation approach based on read alignment patterns across element junction sites (Fig. 5B, see Materials and Methods), which retained 65 of 174 (37%) as high-confidence circular ecDNA elements associated with 33 isolates. Flanking regions were unique within the genome of 97% of high-confidence but only 47% of the low-confidence elements (BLAST, e-value 10^-5^), indicating that repetitive regions generate clipped-read accumulations that confound read-alignment-based circularity detection. Through the same approach, we also resolved the direct terminal repeats (DTR) that are involved in recombination during excision (Fig. 5C).

**Fig. 5.**
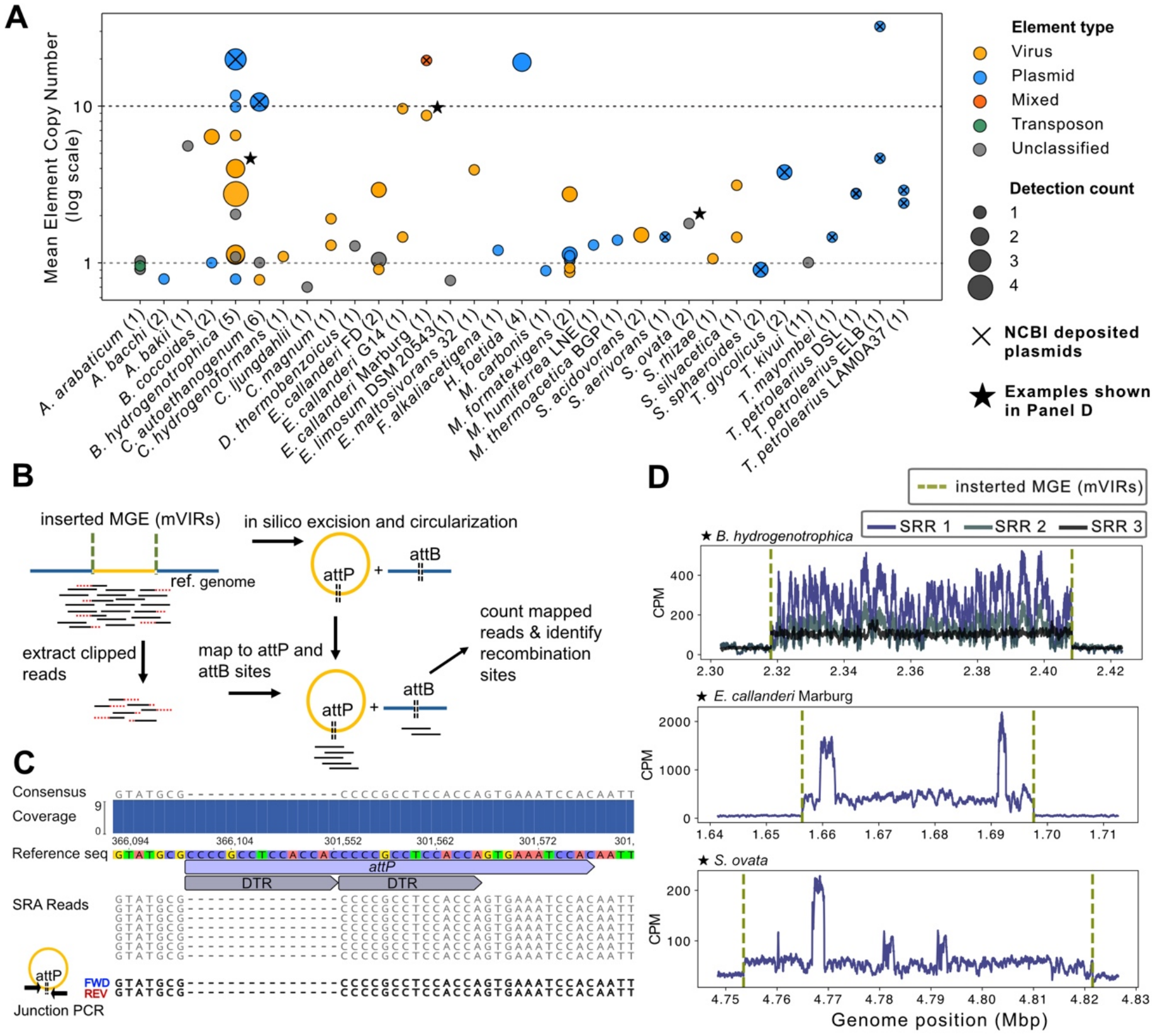
Detection of extrachromosomal circular elements by mVIRs and clipped read realignment. **A.** Mean copy number of each high-confidence ecDNA element from each isolate. Numbers in parentheses after each isolate indicate the number of datasets analyzed, color denotes element type and circle size the number of datasets in which the element was detected. Crosses mark elements corresponding to plasmids already deposited on NCBI, stars mark the three elements shown in panel D. **B.** Workflow for identifying high-confidence circular ecDNA elements among mVIR predictions. Clipped reads are extracted at the element boundaries called by mVIRs and realigned to an *in silico* circularized junction (*attP*) and to the host region devoid of the element (*attB*); elements supported by at least two junction-spanning reads were retained. **C.** Representative realignment of clipped reads at a reconstructed *attP* site, shown for an integrative plasmid in *Moorella thermoacetica* BGP. Coverage indicates the number of reads spanning the junction; direct terminal repeats (DTR) flanking the junction are annotated below the reference sequence. Sanger sequences from junction-PCR are shown below and confirm computational results. **D.** Read coverage in counts per million (CPM) for three chromosomal regions from which an ecDNA element was identified by mVIRs, marked by stars in A. Green dashed lines indicate the boundaries of the integrated element. For *B. hydrogenotrophica*, coverage from three independent datasets (SRR 1-3) is overlaid, illustrating that element detection and copy number vary between datasets.

The 65 high-confidence elements represented several types of mobile genetic elements. Using a multi-pronged classification framework (Priest et al., in preparation; see Materials and Methods; Dataset S7), we identified 23 previously undescribed phages in 12 isolates, 25 plasmids (13 of which were already deposited on NCBI), one transposon, one “mixed” element that met the requirements for both a phage and a plasmid, and 15 unclassified ecDNA elements. Most elements were 2 to 90 kbp in length, the largest reaching 790 kb. Twenty-two of the phages corresponded closely to geNomad-predicted prophage locations (median offset 0.5 kbp) and thus represent excised prophages, indicating that a considerable fraction of predicted prophages is induced during laboratory growth at levels detectable in gDNA datasets. Five of the additional plasmids and twelve of the unclassified elements also occur in integrated forms.

As further evidence of their extrachromosomal nature, we also found that many of these high-confidence elements had an elevated coverage compared to the host chromosome (Fig. 5D). Copy number, calculated as mean element coverage divided by mean coverage of the remaining chromosome, varied from 0.7 to 32 and was mostly between 1 and 4 (Fig. 5A and D), indicating that most elements are present in multiple copies within a subpopulation of the culture. Those with the highest copy number were NCBI-deposited plasmids, induced prophages and a previously undescribed 6.7 kbp plasmid of *Holophaga foetida*.

To validate our analysis experimentally, we performed junction-spanning PCR of the circularized form for ten of the identified ecDNA elements. Six elements in five isolates yielded a product of the predicted size (Fig. S8, Table S2): four prophages of *Eubacterium callanderi* G14, *Sporomusa acidovorans* Mol and *Sporomusa rhizae* RS, and two integrative plasmids of *Moorella carbonis* ACPs and *Moorella thermoacetica* BGP. Sanger sequencing of each amplicon returned the same recombination site that the read-based approach had inferred (Fig. 5C). The six elements exhibited a broad range of *attP*-spanning read counts (3–526), providing support for the selected thresholds. The remaining four elements did not produce an amplicon of the predicted size, plausibly because these elements were not excised under the specific growth conditions. This is supported by the observation that, for the 33 elements for which multiple datasets existed, 18 were detected in only one dataset, suggesting that excision and copy number of integrative elements vary across datasets (Fig. S9) and potentially reflect differences in growth conditions.

Induced prophages and other ecDNA elements are therefore widespread in acetogenic isolates. As two-thirds of them occur in both integrated and excised states, and many at a coverage close to that of the host chromosome, they are difficult to detect by assembly or conventional coverage analyses alone.

### Prophages and ecDNA elements encode a diverse repertoire of accessory genes

To assess whether prophages and ecDNA may contribute functionally or metabolically adaptive traits to their hosts, we assessed their genetic cargo based on clusters of orthologous groups (COG) categories (Fig. 6A, Dataset S8). Compared to the chromosomal proteome, prophages were enriched in mobilome, replication, transcription and unknown function categories (Dataset S8), which likely represent the core phage functions. On top of this core machinery, we also identified genes related to host-defense evasion and persistence, including toxin-antitoxin systems (97 prophages), methyltransferase domains (PF00145, PF02086; 28 prophages) and restriction-modification (RM) domains (PF01420, PF04313, PF04471; 3 prophages). In addition, we found eight antidefense proteins that target CRISPR, RM and Thoeris systems, and 40 proteins of 26 defense systems that may confer superinfection immunity. Similarly, we identified a significant enrichment of defense- and persistence-related cargo in plasmids, including toxin-antitoxin proteins (18 plasmids) and 38 proteins from 19 defense systems, most commonly RM (n=7), and two anti-CRISPR proteins and one anti-RM protein. However, in contrast to prophages, plasmids were also enriched in intracellular trafficking and secretion, and cell cycle control (Fig. 6A) which included type II and type IV secretion systems. Additionally, we found flavodoxin- and ferredoxin domain-containing proteins, and proteins involved in transport, sporulation, and antimicrobial resistance (40) (Dataset S8). Unclassified elements, in contrast, were neither enriched nor depleted in any COG category (Fig. 6A), although six encoded transposases or integrases, suggesting that some of these unclassified ecDNA elements are mobile.

**Fig. 6.**
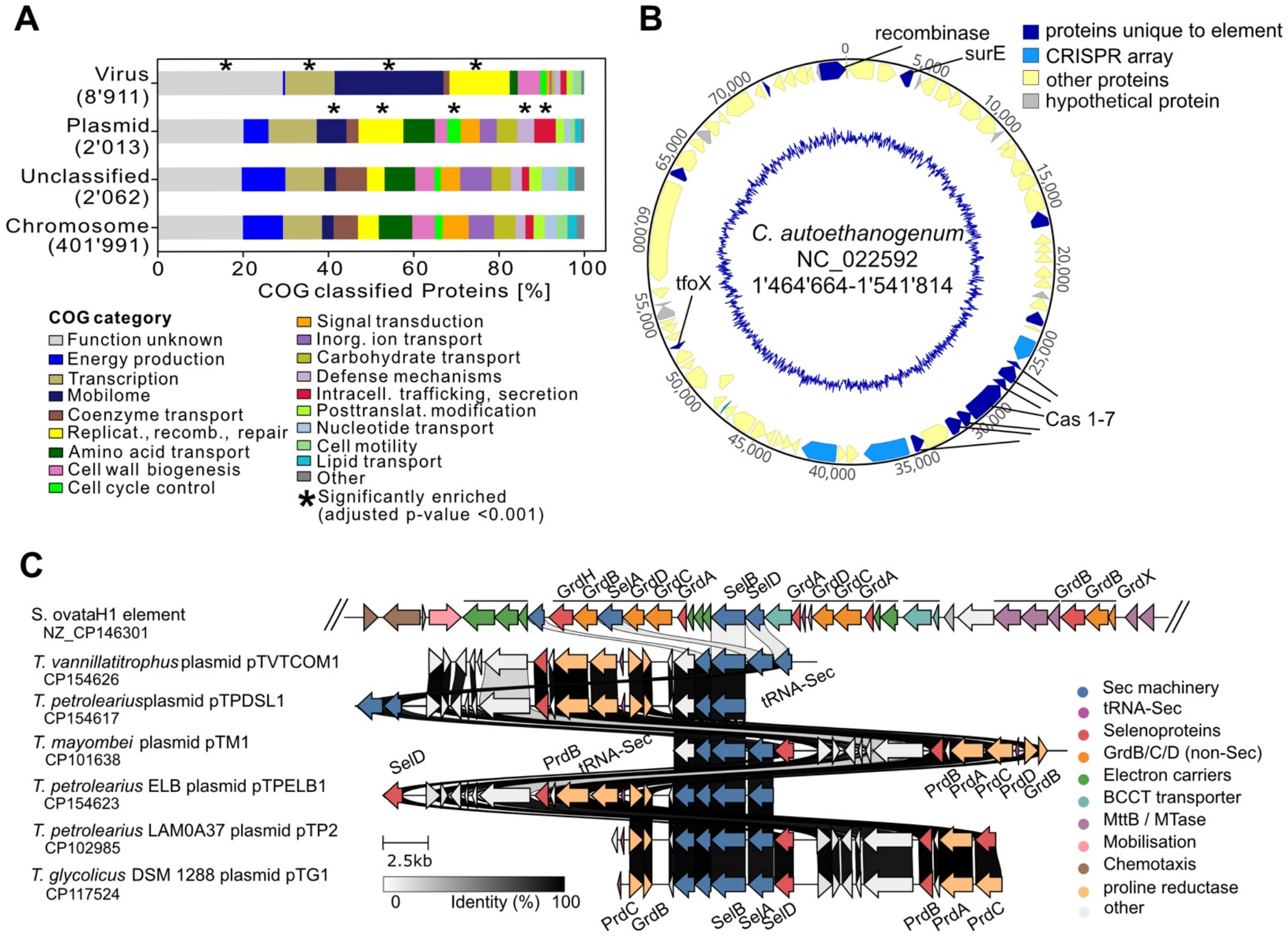
Functional annotation of prophages and ecDNA. **A.** COG category distribution of proteins from prophages, plasmids, unclassified ecDNA elements and host chromosomes (eggNOG-mapper). Asterisks, significant enrichment over the chromosomal proteome (Fisher’s exact test, BH adjusted P < 0.001) **B.** A 77-kbp unclassified ecDNA element in *C. autoethanogenum* excised from the reference assembly (NC_022592) at denoted positions. Encoded proteins were colored based on the uniqueness of proteins compared to the rest of the chromosome with the respective Kegg Orthology (KO) identifier: surE: 5’/3’-nucleotidase, tfoX: DNA transformation protein, Cas 1-7: CRISPR-associated proteins Cas 1,2,3,4,5h,6,7. **C.** Clinker alignment of the *S. ovata* H1 element (NZ_CP146301; top track) against six of the seven *Terrisporobacter* plasmids: pTVTCOM1 (*T. vanillatitrophus*, CP154626), pTPDSL1 (*T. petrolearius*, CP154617), pTM1 (*T. mayombei*, CP101638), pTPELB1 (*T. petrolearius* ELB, CP154623), pTP2 (*T. petrolearius* LAM0A37, CP102985), and pTG1 (*T. glycolicus* DSM 1288, CP117524). Arrows colored by functional category (see legend). Double slashes, sequence not shown; shading, pairwise amino acid identity (0–100%). Scale bar, 2.5 kbp.

A few elements stood out for carrying cargo organized into metabolic modules. A 131 kbp plasmid of *Sporomusa termitida*, for example, encodes redox enzymes, electron-transfer flavoproteins and enzymes of acyl-CoA, pyruvate and propionate metabolism. We further detected a 77 kbp unclassified element in *C. autoethanogenum* (Fig. 6B) that encodes a TfoX/Sxy protein involved in DNA transformation, the stationary-phase survival protein SurE (41), a complete CRISPR-Cas type I-B system and three CRISPR repeat regions (Fig. 6B). This element was predicted to be excised from the chromosome and had DTR (7 nt) and a site-specific DNA recombinase at one edge - a genome arrangement characteristic of temperate phages and other integrative MGEs (42).

Two independent elements carried the complete selenocysteine (Sec) recoding apparatus together with a Sec-dependent Stickland fermentation module. This included a 68 kbp unclassified element in *S. ovata* H1, with a mean copy number of 1.8 (Fig. 6C, top track), and a conserved ∼21 kbp plasmid in seven *Terrisporobacter* isolates (Fig. 6C, bottom tracks), three of which have been described previously (22). Both encode the components required to translate selenoproteins (SelABD and tRNA-Sec), as well as a LysR-family transcriptional regulator hypothesized to be involved in regulating Sec biosynthesis (43). Notably, the *Terrisporobacter* strains lack a chromosomal tRNA-Sec and are thus likely dependent on the plasmid for selenoprotein translation. The *S. ovata* element further encodes the selenoproteins of the glycine/sarcosine/betaine reductase complex (GrdA/GrdB/GrdH), together with the non-Sec components GrdI/GrdE, and three BCCT-family betaine/carnitine/choline transporters for substrate import. Similarly, the *Terrisporobacter* plasmids encode the selenoprotein PrdB of the proline reductase complex together with the remaining components (PrdA/PrdC/PrdD/PrdE). The elements detected here therefore have the potential to mobilize entire defense or accessory metabolic functions.

## Discussion

The biochemistry and biotechnological potential of acetogens have been extensively studied, yet ecDNA elements associated with them have only recently been reported in a few isolates (21, 22, 24, 23, 19). Analyzing the available acetogen isolates, we found that prophages and plasmids are widespread, that they carry signatures of past encounters with other isolates, and that induced prophages and other ecDNA elements are detectable in many isolates under standard laboratory growth.

Prophage inducibility is usually assessed with dedicated induction triggers, such as mitomycin C or hydrogen peroxide (44, 33, 45). Neither our cultures from the PP-DNA-seq nor, to the best of our knowledge, those underlying the public datasets received such treatment. The induction of the 29 prophages reported here using different methods was therefore most likely triggered by cues inherent to cultures, such as nutrient availability (46), metabolic state (47), quorum sensing (48) or basal DNA damage (49, 50). Given that detectability and copy number of elements varied markedly between datasets, many of these culture-inherent triggers are likely specific to growth condition and sampling time. Both lysis and the metabolic burden of carrying a prophage should select for prophage-free subpopulations. However, the toxin-antitoxin systems we detected in more than one-third of the prophages may explain some of their persistence in acetogen isolates, given that such systems have previously been implicated in prophage maintenance (51). The persistence of (pro)phages may also be promoted by benefits they confer to their bacterial hosts (30, 52, 53).

Acetogen elements carried diverse cargo that provides both protection from phage infection, as well as accessory metabolic functions. The observation that phage defense functions were encoded on prophages and statistically enriched in plasmids, is in line with observations from other taxa (54–57) and provides further evidence of their role in disseminating phage defense systems. This is of particular relevance given the high phage activity throughout the anoxic environments that acetogens inhabit (58–60). Furthermore, the lateral transduction signal found in *C. ljungdahlii* suggests that such phages could transfer defense systems, as previously demonstrated (61), along with other genetic modules within the flanking host DNA. Plasmids and unclassified elements also carried metabolic modules involved in central carbon and nitrogen metabolism. Most notably, we found two distinct elements in *S. ovata* and in seven *Terrisporobacter* isolates carrying the complete Sec recoding machinery together with a Sec-dependent Stickland fermentation module. Reports of ecDNA elements carrying Sec machinery are scarce (22), and the convergence of two independent elements in eight isolates on the same module suggests selection for its horizontal acquisition. Bioenergetics may constitute the underlying selective pressure, as the reductive Stickland metabolism generates ATP, and proline reductase couples electron transfer to the Rnf complex (62). The ecDNA elements of anaerobic methanotrophic archaea, which operate the WLP in reverse, carry comparable redox and energy-conservation cargo (63, 64), suggesting that accessory metabolic functions on ecDNA may be more common in WLP-utilizing organisms than previously thought.

These results have practical implications for acetogen biotechnology, where engineering relies on a small set of Gram-positive replicons that are often host-specific (65–67). The conversion of a cryptic *C. autoethanogenum* plasmid into a production vector (21) demonstrates how genomically mined elements can be repurposed as engineering tools. The previously undescribed plasmids identified in this study, together with the copy-number estimates obtained for some of them, can serve as candidates for the development of new replicons. As genome editing in acetogens increasingly exploits endogenous subtype I-B CRISPR-Cas systems (68, 69), the protospacers and their flanking sequences we report could provide a valuable resource for identifying candidate PAM sequences. Furthermore, the identification of spontaneously induced prophages provides an opportunity to assess their potential impact on industrial fermentation, given that phage contamination has repeatedly disrupted large-scale clostridial fermentations (70). Prophage curing could mitigate this and has led to improved growth, solvent production and transformation efficiency in other production organisms (70, 15, 16).

This study is limitated in that the observed prophage induction patterns cannot be generalized across culturing conditions. Moreover, quantifying the impact these elements have on host physiology will require comparison of element-cured acetogen isolates to their respective wild-types. Intriguingly, the subpopulation in which spontaneous excision occurs could be exploited to generate such element-free strains. Acetogen genomes are therefore more dynamic than their reference assemblies suggest, which may provide adaptive advantages in the fluctuating, energy-limited environments these organisms inhabit. Moreover, the elements described here offer concrete targets for testing how they contribute to acetogen biology and biotechnology.

## Materials and Methods

### Genomes and metadata of isolated acetogens

We obtained the genomes and associated metadata for acetogen isolates available in NCBI and DSMZ as of July 2025, based on Poehlein et al. (2025) (Dataset S1). A phylogenetic tree was constructed using a concatenated alignment of 74 single-copy bacterial marker genes using GToTree (71) rooted on *E. coli* K-12 (NZ_CP097881). The tree was visualized with iTOL (72). Statistical analyses on the number of prophages and plasmids per isolate were performed in RStudio (v.2026.11.0+203) using a generalized linear mixed model (GLMM) with a negative binomial distribution, fitted with the glmmTMB package (73) to account for overdispersion in count data. Taxonomic host family was included as a random effect, genome size (Mbp) as an offset, and statistical significance was evaluated using two-sided p-values.

### Prophage and plasmid prediction

Prophages were predicted in the acetogen genomes using three bioinformatic tools, geNomad (v.1.8.0) (74), VIBRANT (v.1.2.0) (75) and VirSorter2 (v.1.0.6) (76), each with default parameters. The unfiltered outputs were compared using MMseqs2 (v.14.7) easy-cluster (77), with a unidirectional coverage threshold of 50% used to identify predictions of the same region from different tools. Since geNomad yielded the highest fraction of prophages that were also predicted by at least one of the other two tools (81%; Fig. S1), we used geNomad predicted prophages only for downstream analysis. Plasmids were predicted with geNomad only, with default parameters and without additional filtering.

### Prophage clustering & gene-sharing network

Prophages were clustered into vOTUs at 85% coverage and 95% average nucleotide identity, using fastANI (78) with a fragment length of 1,000 bp. Additionally, prophages were clustered based on a gene-sharing network created by vConTACT2 (v.0.11.3) with default parameters (31).

### CRISPR-Cas systems and spacer analysis

CRISPR-Cas systems and spacers were identified using CRISPRCasFinder (v.4.3.2) (79) with the “-cas” option using default parameters. Spacers were compared against the NCBI RefSeq virus and plasmid databases (80) and the collection of acetogen reference genomes, including predicted prophages and plasmids, using blast-plus (v.2.14.1) (81) with the blastn-short flag. To avoid spacer-spacer hits, CRISPR arrays were masked on the acetogen genomes using bedtools (v.2.31.0) (82). Only spacers with >90% alignment coverage, alignment length of 21 bp and a maximum of one mismatch were retained. Spacers were then deduplicated using the number of mismatches and the alignment length as primary criteria. Deduplication was applied to each spacer individually when counting total matches, and to spacer-element pairs when identifying spacer acquisition between isolates. Expected False Discovery Rate (FDR) of the matches was 0.06% based on probability of random sequence matches (Dataset 5). To assess whether regions of chromosomal spacer hits might represent additional MGEs we compared the proximity of MGE marker proteins to a simulated spacer set (see Supplementary Methods).

### Identification of circular ecDNA elements

To identify circular ecDNA elements in acetogen isolates, all publicly available WGS datasets of isolates in the NCBI SRA were retrieved (24.05.2025). We subsequently filtered to retain only those whose species description matched one of the isolates in our collection and whose coverage of the reference assembly was ≥99%, computed with samtools (v.1.17) (83) and bedtools (2.31.0) (82). The mVIRs tool (v.1.1.1; parameters: -m -ml 2000) (39) was then applied to the filtered datasets to identify circular sequences of at least 2,000 bp in length. To identify high-confidence elements among mVIRs predictions, we developed a computational validation approach using realignment of clipped reads (Fig. S10, see Supplementary Methods). Identified elements were classified into ecDNA type categories according to Priest et al. (in preparation).

### Functional annotation

We combined the predicted prophages and ecDNA elements, and previously deposited acetogen plasmids on NCBI with the bacterial chromosomes for functional annotation. Where mVIRs elements intersected with predictions from geNomad, the more precisely resolved boundaries of the mVIRs element were used. Open reading frames (ORFs) were predicted using prodigal (v.2.6.3) (84) and annotated using eggNogg-mapper (v.2.1.12; default parameters) (85) (86). Additional protein annotations were retrieved through interproscan (v.101.0; default parameters) (87). COG categories were retrieved from eggNogg-mapper output directly, except for the Mobilome (X) category, for which COG accession numbers were compared to the COG database on NCBI, accessed on 13.03.2026. Enrichment of COG functional categories was assessed using Fisher’s exact test, comparing protein counts per COG category and element types compared to the chromosome. P-values were corrected for multiple testing using Benjamini-Hochberg false discovery rate (FDR). Occurrence of proteins involved in toxin-antitoxin functions was inferred by comparing Interproscan identifiers (IPR) (87) to the TASmania bacterial Toxin-Antitoxin Systems database (88). Proteins representing auxiliary functions in prophages were only reported when they were encoded between two marker genes of the mobilome (X) COG category, following the latest standards in reporting viral auxiliary metabolic genes (89). Antimicrobial resistance genes were identified using AMRFinderPlus (v.4.0.15; default parameters) (40). Genes involved in defense systems and anti-defense systems were identified using DefenseFinder (3.0.0) (90). Pairwise alignments between the annotated ecDNA elements were computed and visualized with clinker (v0.0.32; default parameters) (91).

### Bacterial growth condition

The organisms used in this study were purchased from Deutsche Sammlung von Mikroorganismen und Zellkulturen (DSMZ). For growth experiments, *C. autoethanogenum* and *C. ljungdahlii* were cultivated statically and anaerobically at 37 °C in a modified MES-buffered PETC medium (92) with 56 mM fructose and an N₂:CO₂ (80:20 [v/v]) atmosphere at 0.5 bar overpressure. Growth was assessed by measuring the Optical density at 600 nm (OD_600_) with a GENESYS^TM^ 30 Visible Spectrophotometer (Thermo Fisher Scientific). *S. ovata* and *A. woodii* were cultivated statically and anaerobically at 35 °C in modified DSMZ media 311 with 30 mM sodium pyruvate and modified DSMZ medium 135 with 54 mM fructose, respectively. Both media were supplemented with modified Wolin’s mineral solution and Wolin’s vitamin solution as described in DSMZ medium 141.

### Particle-protected and genomic DNA isolation

Particle protected DNA was isolated from early-stationary to stationary culture supernatant (n=1), from 25-500 ml depending on which volume yielded sufficient DNA, using established ultracentrifugation-based protocols (24) with slight modifications (see Supplementary Methods). Particle-protected DNA was extracted using either the Norgen Phage DNA Isolation Kit (Norgen Biotek Corp.) (*C. autoethanogenum* and *C. ljungdahlii*) or the MasterPure Complete DNA and RNA Purification Kit (Epicentre, Chicago, IL, USA) (*A. woodii* and *S. ovata*, see Supplementary Methods).

Genomic DNA of *C. ljungdahlii* was isolated at early stationary phase using the QIAGEN DNeasy Blood and Tissue Kit with the Gram-positive bacteria pre-treatment protocol, with a modified lysis buffer containing 20 mM Tris-Cl (pH 8.0), 2 mM EDTA, and 1.2% Ecosurf. Lysozyme was added freshly at 20 mg/mL prior to use.

### Transmission electron microscopy

Enriched phage particles were negatively stained with 3% (w/v) phosphotungstic acid and examined by transmission electron microscopy (TEM) using a JEM-1011 transmission electron microscope (JEOL, Tokyo, Japan).

### Illumina sequencing and coverage calculation

Particle-protected DNA and gDNA were subjected to whole-genome short-read sequencing on an Illumina NovaSeq X Plus instrument, producing 200 Mbp of 2 × 151 bp reads per library. Raw reads were trimmed and quality filtered using bbmap (v.39.01) (93) and mapped to the respective reference genome using bowtie2 (2.5.4) (94). Normalized read counts per million (CPM) were obtained using samtools (v. 1.17) (83) and bedtools (v. 2.31.0) (82). To confirm circularity of induced prophages and to locate their precise boundaries, clipped reads at the ends of prophage regions with elevated coverage were extracted and realigned to the junction of the circularized phage genome in Geneious Prime 2026.0.2 (Biomatters Ltd., Auckland, New Zealand).

### Junction PCR and Sanger sequencing

Outward-facing primer pairs were designed against the terminal regions of each element so that only a circularized form of the element yields an amplicon. Primer sequences, predicted product sizes and annealing temperatures are listed in Table S2. Reactions were performed with DreamTaq (Thermo Fisher Scientific) with 5 ng of genomic DNA from independent cultures of the respective isolate, using 25 cycles. DNA was separated by electrophoresis on a 2% (w/v) agarose gel prepared in Tris-acetate-EDTA (TAE) buffer and stained with GelGreen® Nucleic Acid Gel Stain (10,000× in DMSO; Merck, Darmstadt, Germany) according to the manufacturer’s instructions. O’RangeRuler™ 50 bp and 100 bp DNA ladders (Fermentas, Vilnius, Lithuania) were used as molecular size markers. Produced Sanger sequences were aligned to the in silico reconstructed *attP* reference to confirm the recombination site.

## Acknowledgements

We would like to thank Emilie Skoog for her helpful suggestions and feedback. This work was supported by the Swiss National Science Foundation grants 10001203 and 226487 (Starting Grant) to M.C.S.

## Author Contributions

DC and MCS designed the study. Computational analyses were performed by DC with input of MCS and TP. TB, DC and AP performed PP-DNA extraction and read mapping. DC performed gDNA extraction. LH performed junction PCR and gel visualization. AP performed TEM. Classification of ecDNA elements was performed by TP. The project was supervised by MCS with support from TP and AP. Funding was acquired by MCS. DC, TP and MCS wrote the manuscript, with input from all co-authors.

## Data availability

The genome assemblies analysed in this study are available on NCBI under the accessions listed in Dataset S1. Accessions for the 93 publicly available datasets reanalyzed here are listed in Dataset S6. Code for mVIRs-based high-confidence circular ecDNA validation pipeline, as well as other key analyses are available at https://github.com/envmicrobiol-ethz/Crippa_et_al_2026. The phylogenetic tree, the Sanger sequences of the junction PCR amplicons, the geNomad prophage and plasmid predictions, the detected high-confidence ecDNA elements, the CRISPR spacer sequences and the phage genomes recovered by particle-protected DNA sequencing are available on Zenodo (https://doi.org/10.5281/zenodo.25488674). Raw sequencing reads generated in this study (four particle-protected DNA datasets and gDNA from *C. ljungdahlii*) have been deposited in the NCBI SRA under the following accession numbers (BioProject, Biosample, SRA): *C. autoethanogenum* (PRJNA1580823, SAMN66286029, SRR42434020); *C. ljungdahlii* (PRJNA13492, SAMN66284898, SRR42432728); *C. ljungdahlii* gDNA (PRJNA13492, SAMN66284899, SRR42432727) *S. ovata* DSM 2662^T^ (PRJNA205246); and *A. woodii* DSM 1030^T^ (PRJNA60713).

## Competing interests

The authors declare no competing interests.

## Notes

### Competing Interest Statement

The authors have declared no competing interest.

