## Supplemental Material for "Spontaneously induced prophages and extrachromosomal DNA elements are pervasive in acetogenic bacteria"


This file contains:

Supplementary Methods

Supplementary Figures (1-10)

Supplementary Tables (1-2)

### Supplementary Methods

#### CRISPR spacer proximity to MGE marker proteins

To assess whether regions of chromosomal spacer hits might represent additional MGEs, the interproscan accession numbers within a ± 10 kbp genomic window around each spacer match were compared to the protein accessions of a MGE marker protein dataset (Priest et al., in preparation). As control, 1,000 randomized sets of simulated spacers were created from the acetogen genomes using a custom python script https://github.com/envmicrobiol-ethz/Crippa_et_al_2026, where the same proximity analysis was performed. The proportion of genomic windows around spacers that contained MGE marker proteins was used as the test statistic, and an empirical one-sided permutation P-value was calculated with a +1 correction.

#### Identifying high confidence mVIRs elements by realigning clipped reads

To curate the circular ecDNA hits from mVIRs, we developed a computational validation method. The method extracts clipped reads (i.e. partial alignments) at element boundaries and realigns them to the reconstructed circularized junction site of the element (hereafter the *attP* site) and, for elements that also exist in an integrated state, to the host region devoid of the excised element (hereafter the *attB* site) (workflow depicted in Fig. S10). Soft- and hard-clipped reads at the element boundaries were extracted with samtools view (v.1.17) (1). The putative element was then excised and circularized *in silico* by concatenating the last and first 200 bp (*attP*). The *attB* site devoid of the element was constructed by extracting and concatenating 200 bp of each chromosomal region of the reference genome flanking the element, using biopython (2). The extracted clipped reads were realigned to the reconstructed *attP* and *attB* sites using minimap2 (v.2.22; parameters -ax sr) (3). Reads were retained as confidently spanning the junction only when they met three criteria: (i) they were not clipped anymore, (ii) they spanned at least 10 bp on each side of the junction, and (iii) they had a mapping quality of ≥30. An element was considered high-confidence when at least two such reads were detected, a threshold comparable to those used before (4, 5). For elements smaller than 4,000 bp, at least one read had to be detected at each of the *attP* and *attB* sites. Multiple occurrences of the *attL* and *attR* sites in the genome were determined with blast-plus (v.2.14.1) (6) at an e-value cutoff of $10^{-5}$ and were used, in conjunction with manual inspection of element boundaries, to further verify high-confidence elements.

#### Particle-protected DNA isolation

Phage particles were pelleted either by ultracentrifugation at 36,000 × g for 2 h at 15–21°C (*A. woodii* and *S. ovata*) or PEG-8000-based precipitation (*C.autoethanogenum* and *C. ljungdahlii*). For the latter, sodium chloride was added to a final concentration of 1 M, followed by polyethylene glycol (PEG 8000) to a final concentration of 10% w/v. Samples were then incubated at 4 °C overnight and subsequently centrifuged at 12,000 × g for 15 min at 4 °C.

MasterPure Complete DNA and RNA Purification Kit (Epicentre, Chicago, IL, USA) *(A. woodii* and *S. ovata)* was followed proteinase K-mediated lysis at 65°C for 20 min and protein precipitation, DNA was precipitated with isopropanol at −20°C for 30 min, pelleted by centrifugation at 13,000 × g for 10 min at 4°C, washed with 70% ethanol, and resuspended in 30 µL of EB buffer.

### Supplementary Figures

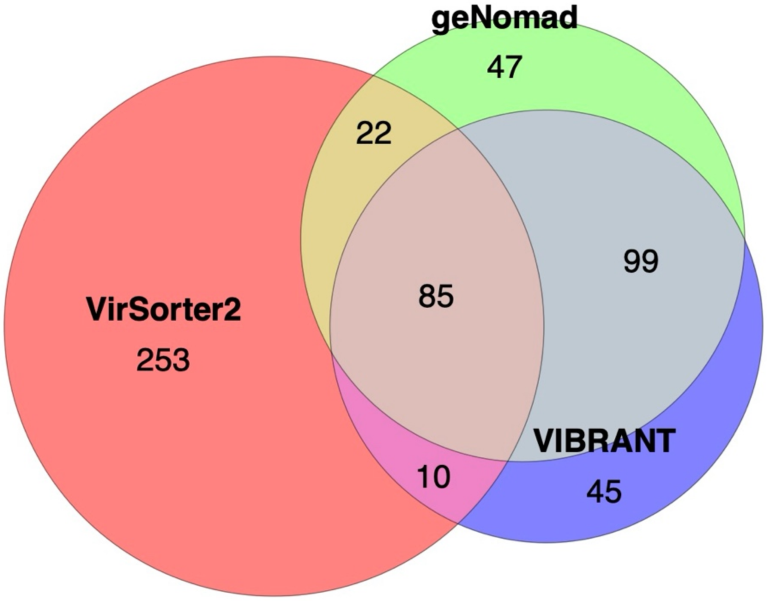


**Supplementary Fig. 1. Agreement among virus prediction tools for identifying prophages in acetogenic isolates.** Ven-Diagram showing numbers of prophages that were predicted to be in the same genomic regions (mmseqs-easy-cluster with unidirectional coverage of 50%) by geNomad (v.1.8.0) (7) *VIBRANT (v.1.2.0) (8) and VirSorter2* (v.1.0.6) *(9).*

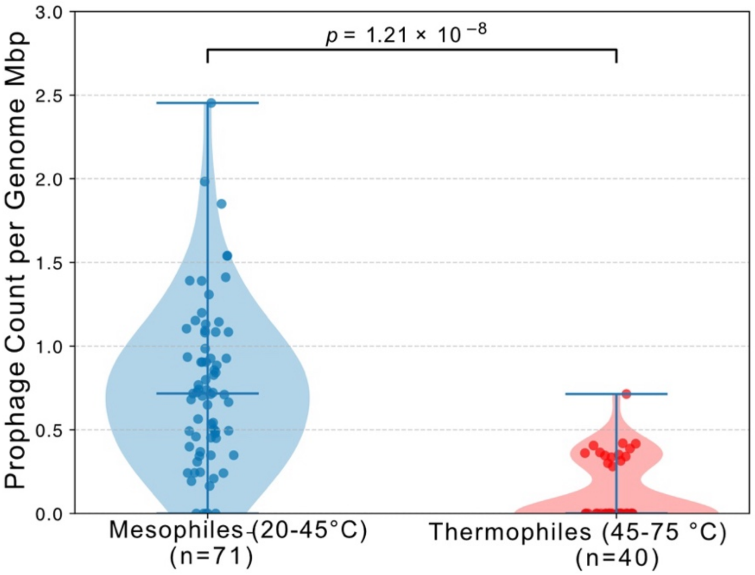


**Supplementary Fig. 2. Mesophilic acetogens encode more prophages than thermophilic.** Prophage count per genome Mbp is statistically significantly higher in mesophiles (20-45°C) than thermophiles (45-75°C) based on a Generalized linear mixed model (GLMM) with a negative binomial distribution (see Table S1, Methods).

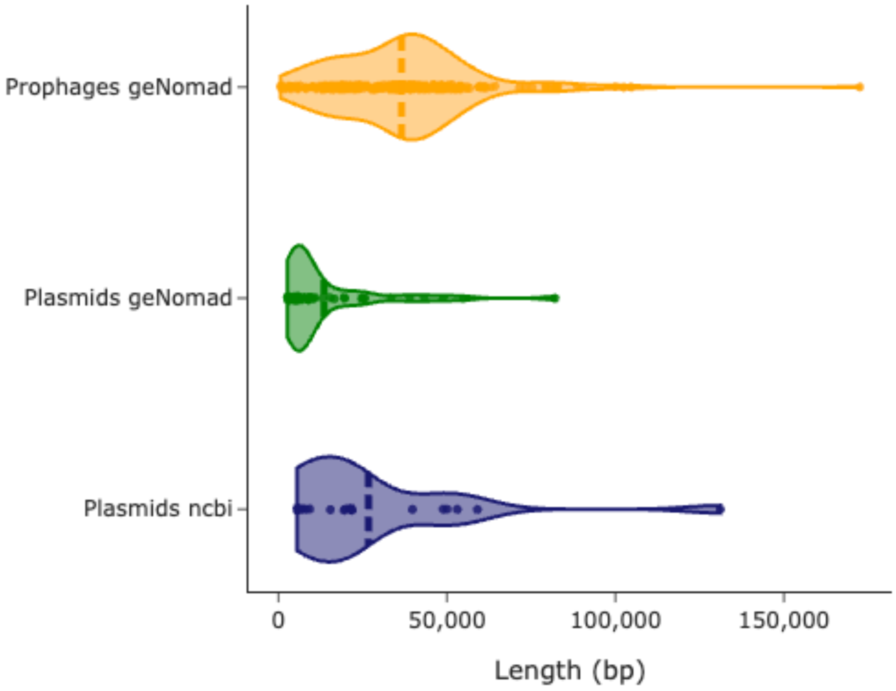


**Supplementary Fig. 3**. **Length distribution of predicted prophages and plasmids.** Shown in base pairs (bp) for prophages predicted by geNomad (top), plasmids predicted by geNomad (middle) and plasmids retrieved from NCBI (bottom), with a vertical dashed line depicting mean length.

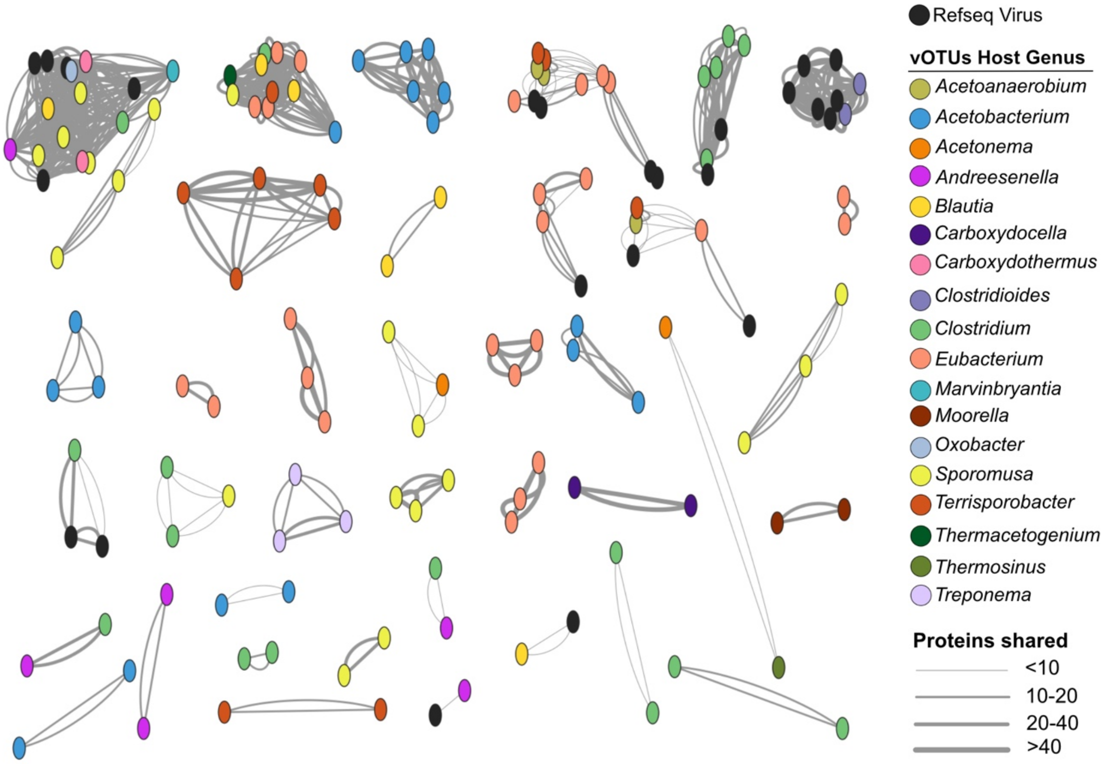


**Supplementary Fig. 4. Gene-sharing network of the identified viral clusters among predicted acetogenic vOTUs**. Nodes represent vOTUs and are colored according to their host genus. Edge thickness indicates the number of proteins shared between vOTUs. The network was constructed with vContact2 and visualized using Cytoscape.

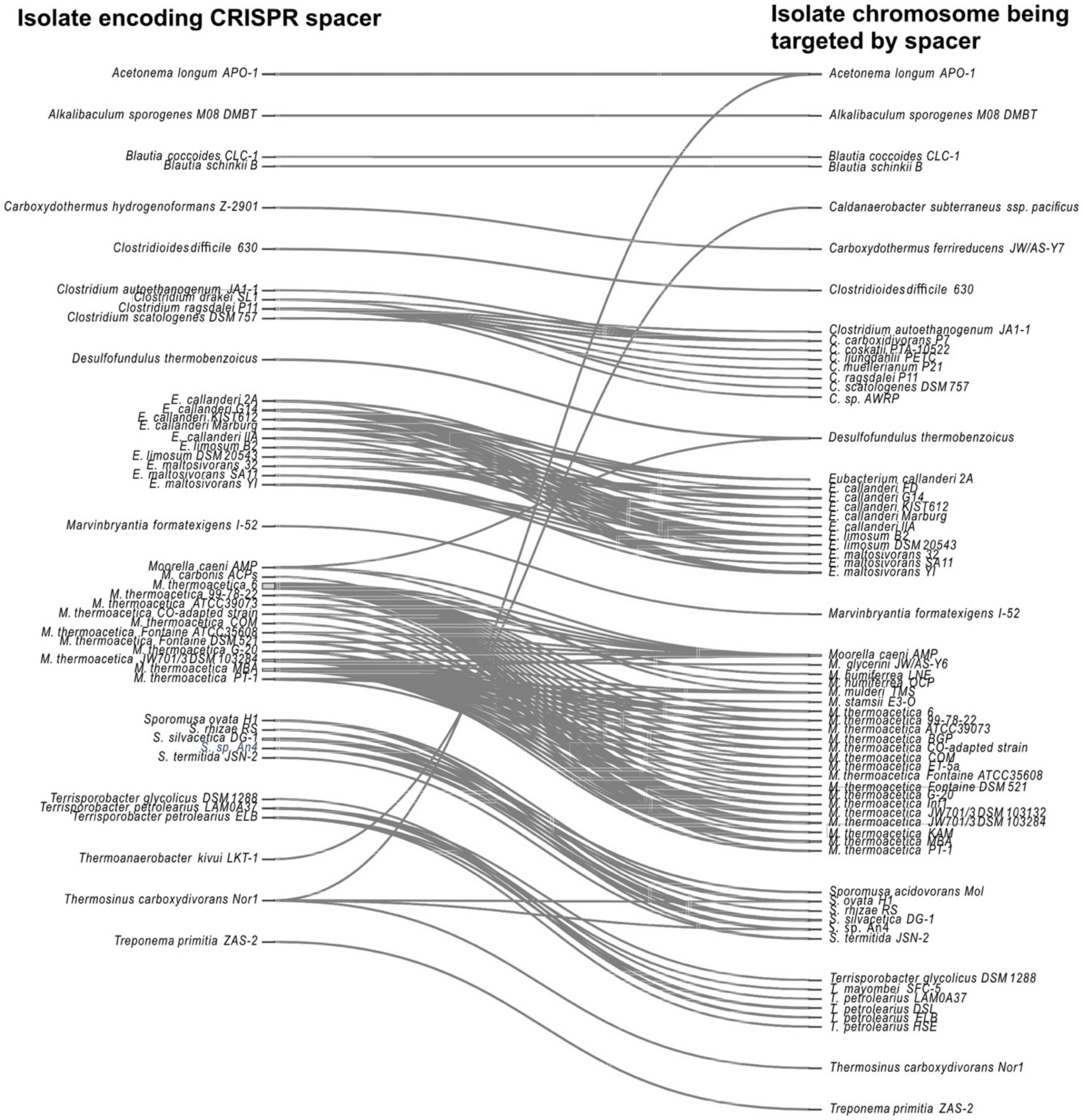


**Supplementary Fig. 5. Chromosomal spacer matches from putative additional integrative mobile genetic elements (MGE).** Sankey plot linking isolates encoding the CRISPER spacers (left) to isolate containing chromosomal regions matching the spacer target (right). Isolates were grouped by genus. Isolates encoding the spacer and isolates encoding the putative integrative MGE are almost exclusively from the same genus (96%) suggesting relatively narrow host ranges and providing additional evidence that the spacers represent genuine matches.

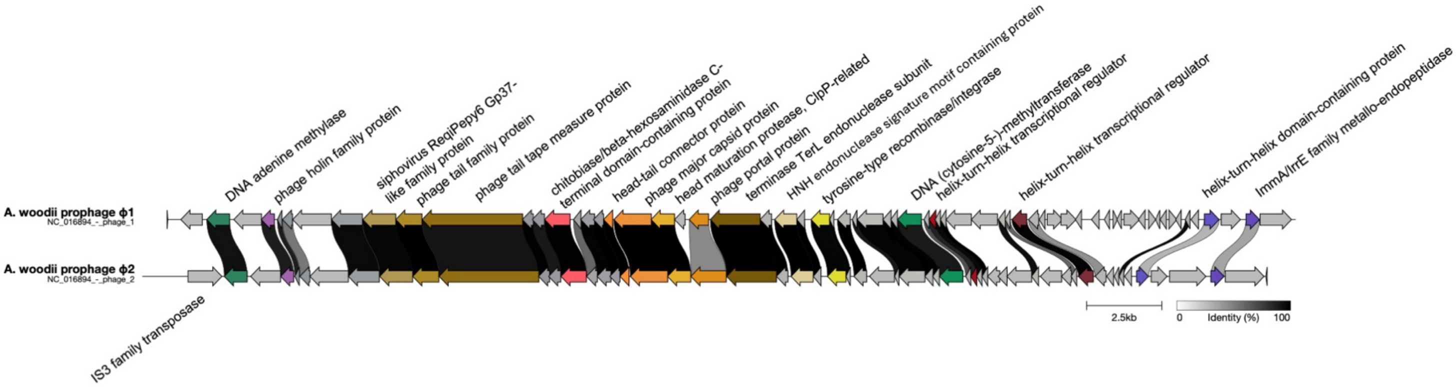


**Supplementary Fig. 6. Clinker alignment of the two spontaneously induced prophages in *A. woodii.*** The two phages were detected through particle-protected DNA sequencing of the bacterial culture grown on Fructose and minimal medium and exhibit high amino acid similarity across recombinases, structural phage proteins, and transcriptional regulators. Shading between tracks indicates amino acid similarity between pairs of proteins. Scale bar, 2.5 kb.

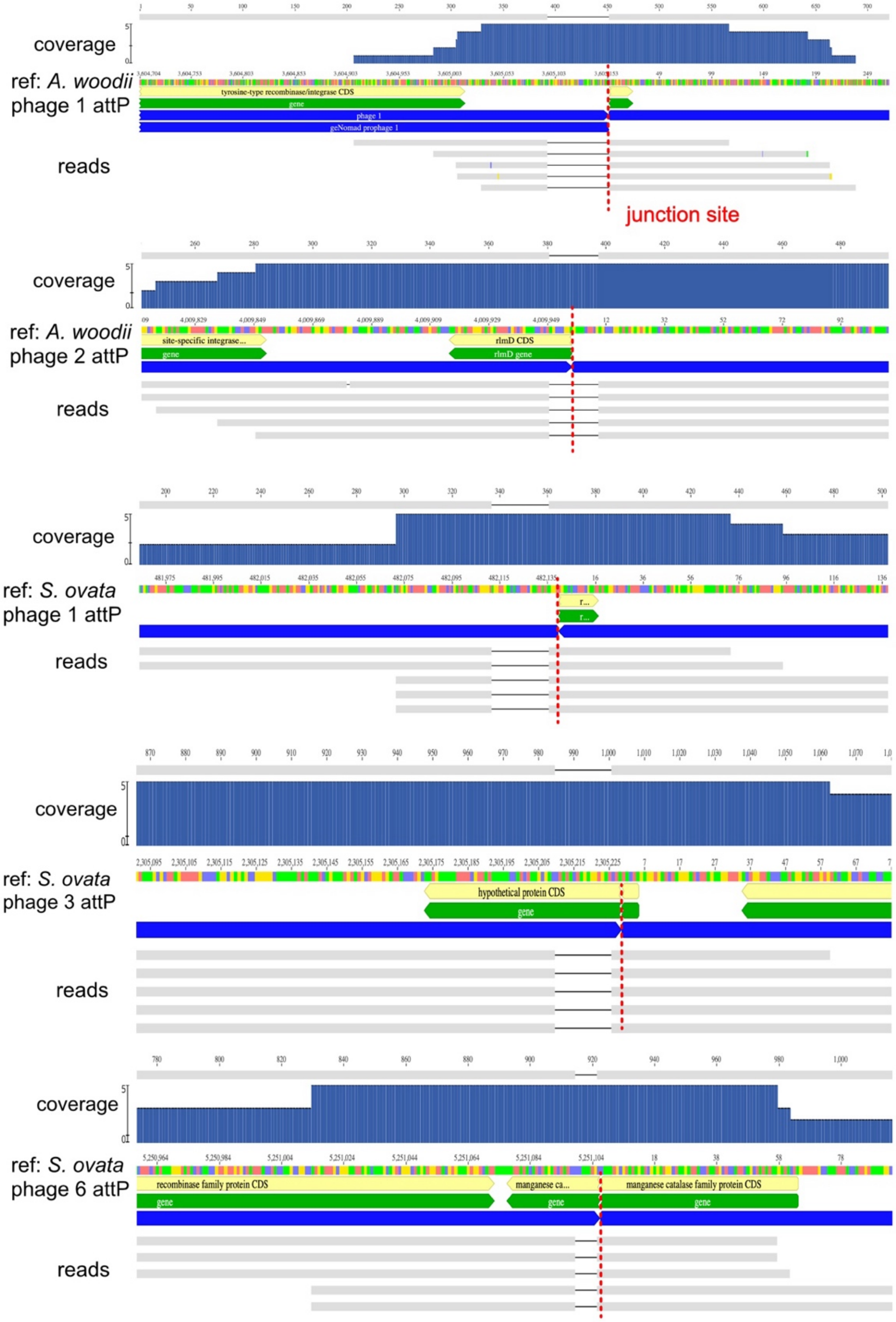


**Supplementary Fig. 7. Confirmation of circularity for phages detected in particle-protected DNA sequencing.** Alignment files of the *attP* junction site of induced prophages with reads extracted from the *attL* and *attR* sites of regions with elevated read coverage in the PP-DNA-seq experiments. Read coverage is shown above the reference sequence with individual reads spanning the junction (red dashed line) shown below.

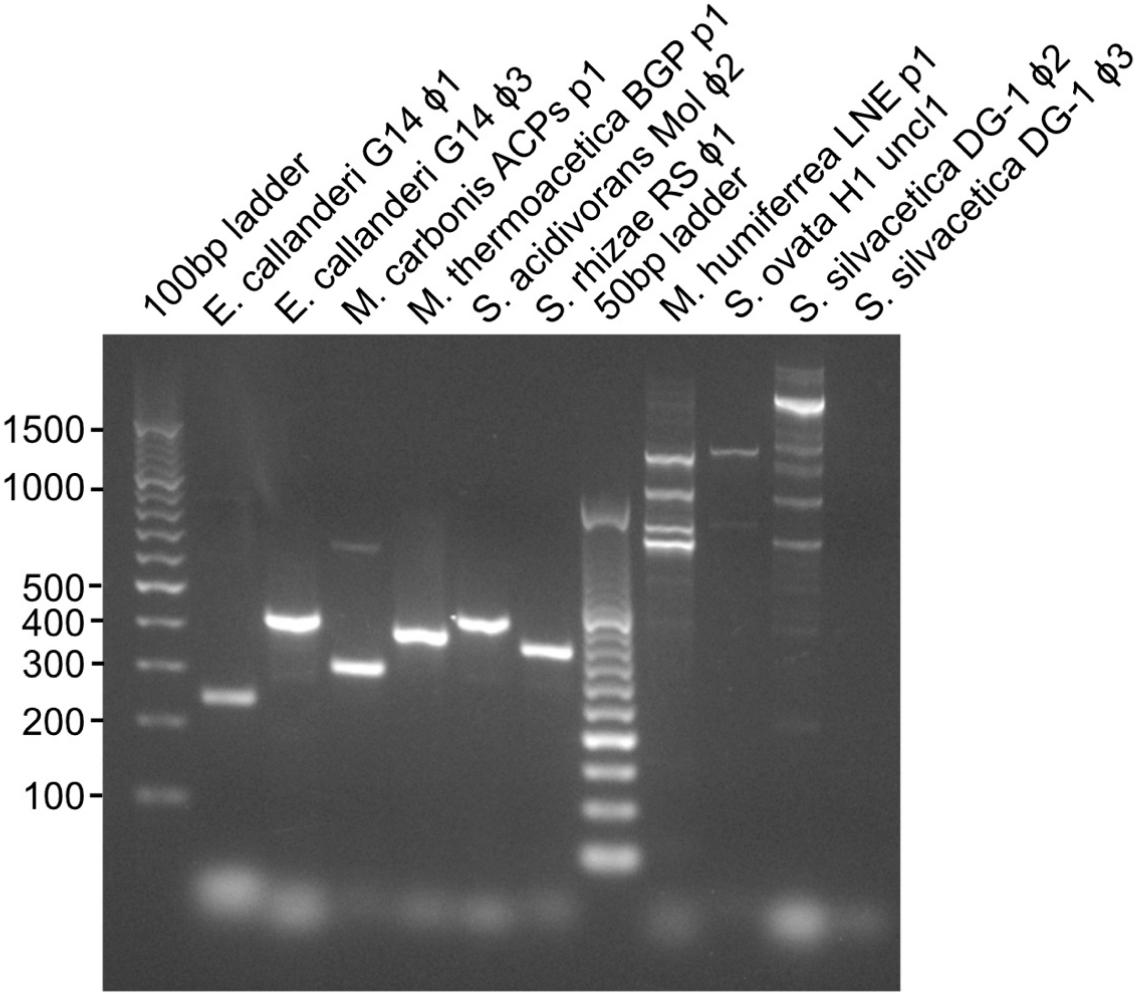


**Supplementary Fig. 8. Junction PCR across the *attP* sites of ten extrachromosomal DNA elements.** Outward-facing primers yield a product only if the element is present in a circularized form. Lanes: 1 O’RangeRuler 100 bp ladder; 2, *Eubacterium callanderi* G14 ϕ1 (274 bp); 3, *Eubacterium callanderi* G14 ϕ3 (475 bp); 4, *Moorella carbonis* ACPs p1 (320 bp); 5, *Moorella thermoacetica* BGP p1 (419 bp); 6, *Sporomusa acidovorans* Mol ϕ2 (463 bp); 7, *Sporomusa rhizae* RS ϕ1 (401 bp); 8, O’RangeRuler 50 cp ladder; 9, *Moorella humiferrea* LNE p1 (314 bp); 10, *Sporomusa ovata* H1 uncl1 (400 bp); 11, *Sporomusa silvacetica* DG-1 ϕ2 (380 bp); 12, *Sporomusa silvacetica* DG-1 ϕ3 (310 bp). Values in parentheses are the expected amplicon sizes. Element identifiers, primer sequences, melting temperatures and annealing temperatures are listed in Table S2. Products of the expected size were obtained in lanes 3 to 8. 2% (w/v) agarose gel in TAE buffer, stained with GelGreen.

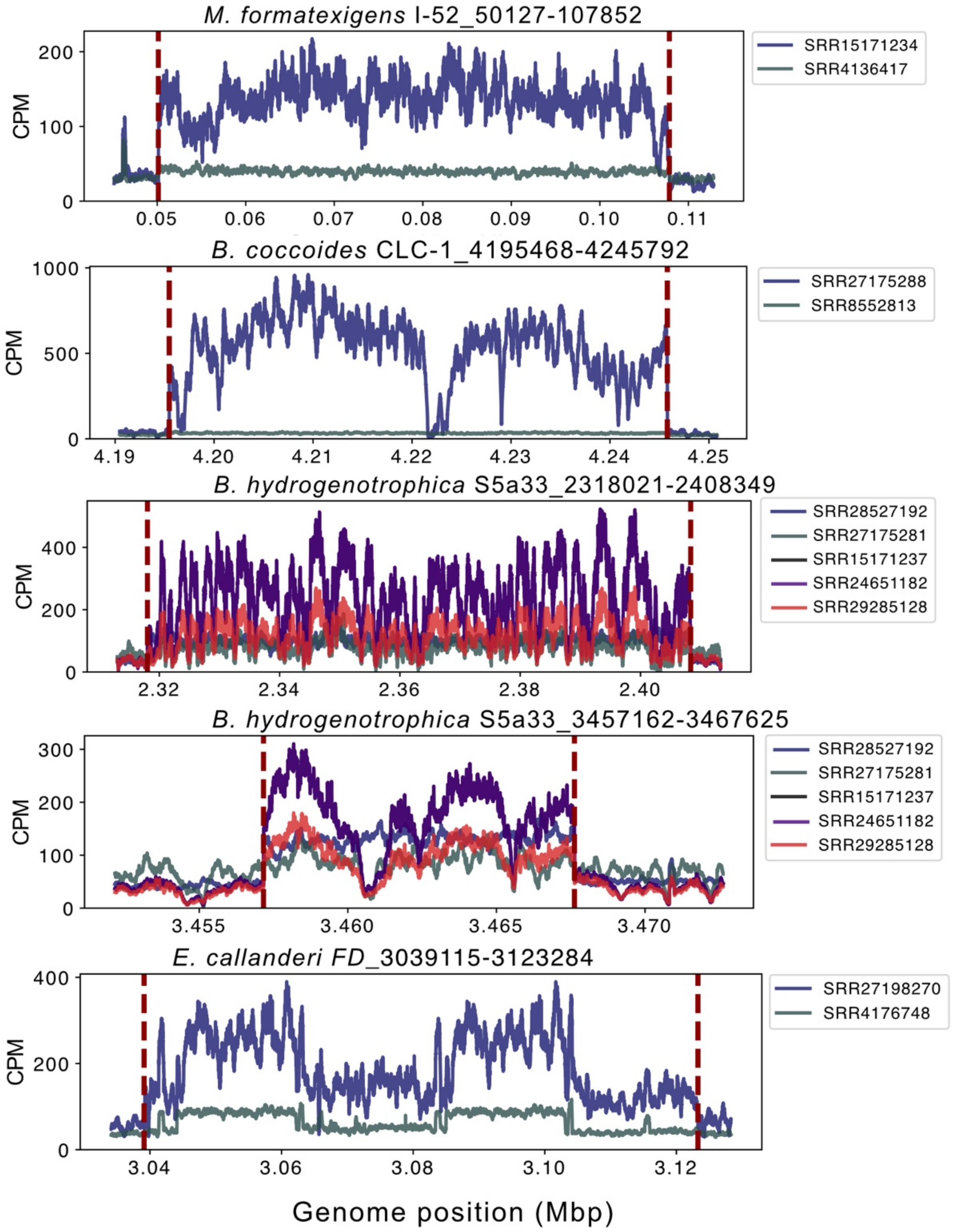


**Supplementary Fig. 9. Excision and copy number of ecDNA elements is dataset specific.** Selected examples of read coverage plots calculated as counts per million (CPM) in chromosomal regions where excision and independent replication of an ecDNA element is strongly dependent on the specific sample analyzed (identifier from Sequencing Read Archive (SRA). Increased coverage within the element boundaries (red dashed lines) compared to the adjacent chromosome indicates excision and independent replication of the element (i.e. prophage induction).

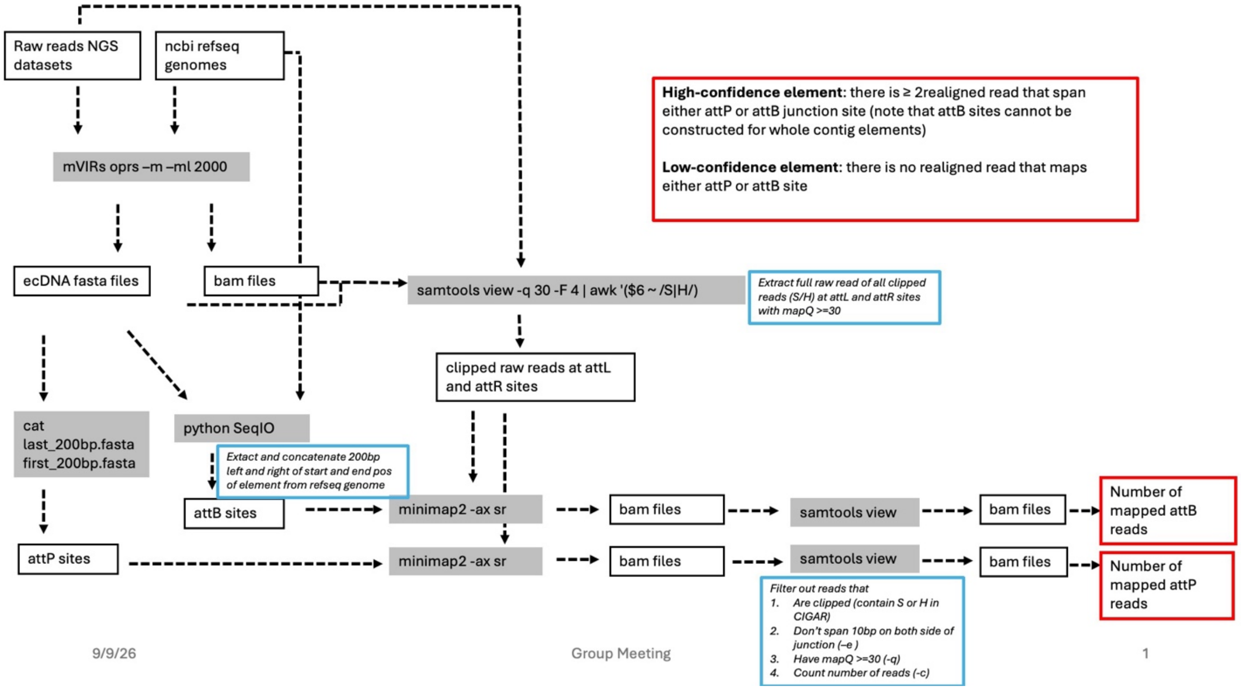



**Supplementary Fig. 10. Computational workflow for identification of high-confidence circular ecDNA elements among mVIRs predictions**. White boxes describe the data type, and grey boxes depict programs and options used to process them. Red boxes indicate the final data type where thresholds are applied.

### Supplementary Tables

**Supplementary Table. 1.** Output of the generalized linear mixed model (GLMM) with a negative binomial distribution that was fitted using the glmmTMB package to account for overdispersion in prophage (top) and plasmid (bottom) count data. Taxonomic host family was included as a random intercept and genome size (Mbp) as an offset. The among-family random-effect variance was 0.003 (SD = 0.054), and the estimated NB2 dispersion parameter was 15.7 for the prophage model. The estimated NB2 dispersion parameter was 0.407 for the plasmid model.

| **Prophages (geNomad)** | | | | | |
|---|---|---|---|---|---|
| **Variable** | Estimate | Std. Error | z value | Pr(>\|z\|) | Significance |
| **(Intercept)** | -0.0975288 | 0.5361667 | -0.182 | 0.856 | |
| **mesophile vs. thermophile** | -1.8493414 | 0.3245122 | -5.699 | 1.21E-08 | *** |
| **host associated vs. free living** | -0.5693467 | 0.4423026 | -1.287 | 0.198 | |
| **GC content (mol)** | 0.009985 | 0.0101708 | 0.982 | 0.326 | |
| **CRISPR spacer count** | 0.0001707 | 0.0013599 | 0.126 | 0.9 | |
| **Plasmids (geNomad)** | | | | | |
| **Variable** | Estimate | Std. Error | z value | Pr(>\|z\|) | Significance |
| **(Intercept)** | -20.48 | 10670 | -0.002 | 0.998 | |
| **mesophile vs. thermophile** | -0.3348 | 0.6931 | -0.483 | 0.629 | |
| **host associated vs. free living** | 18.68 | 10670 | 0.002 | 0.999 | |
| **GC content (mol)** | -0.0009852 | 0.02939 | -0.034 | 0.973 | |
| **CRISPR spacer count** | -0.0005759 | 0.0031 | -0.186 | 0.853 | |

**Supplementary Table 2.** Primers used for junction PCR across the *attP* sites of extrachromosomal DNA elements. Lane numbers refer to Supplementary Fig. 9. Element identifiers correspond to Dataset S7.

| Lane | Isolate | Element ID | Primer pair | sequence fwd/rev | Annealing (°C) | Product (bp) |
|---|---|---|---|---|---|---|
| 2 | *Eubacterium callanderi* G14 | NZ_CP132137_1306464-1356699 | phage1_attP | CCGACTATTCAAGATCGGTCA/<br>AACGTGGAAGATGCCCGAAA | 55 | 274 |
| 3 | *Eubacterium callanderi* G14 | NZ_CP132137_4291308-4329864 | phage3_attP | CAGAAACGTCTCGGGCATGA/<br>GCTCTCGATCCAAAAGATCGG | 57 | 475 |
| 4 | *Moorella carbonis* ACPs | CP136420_1679784-1741145 | plasmid1_attP | CACCCCTTTTCCCTCCCTTG/<br>TGACGGCAGCCTGGAAATAG | 57 | 320 |
| 5 | *Moorella thermoacetica* BGP | NZ_CP136416_301552-366113 | plasmid1_attP | AGCAAGGCTTTCCTTCCACC/<br>GCGTGCTAATGTTGTCGAGC | 59 | 419 |
| 6 | *Sporomusa acidovorans* Mol | NZ_CP155571_4175621-4218154 | phage2_attP | TGGCAGAACAAACTACATTGGA/<br>TAACGGGGGTATAGCGGGAA | 59 | 463 |
| **7** | *Sporomusa rhizae* R | NZ_CP156925_739818-796771 | phage1_attP | CTGGGGACAGAATACACGCA/<br>GCTTGAGCATGACGTAACGG | 59 | 401 |
| 9 | *Moorella humiferrea* LNE | NZ_CP136418_1522674-1553096 | plasmid1_attP | AAAGTGCCCCCTCCTTTTCC/<br>TGGTAAGAACCCTGGTTGCC | 59 | 314 |
| 10 | *Sporomusa ovata* H1 | NZ_CP146301_4753467-4821508 | uncl1_attP | CCGGCCCTAAAATGACACAC/<br>ATCTGCCCTACTTCAGCACC | 59 | 400 |
| 11 | *Sporomusa silvacetica* DG-1 | NZ_CP155573_905010-955324 | phage2_attP | AAAATAGCCGGGGTTAGCGG/<br>CATTCGCGGCAACGGTTTT | 53 | 380 |
| 12 | *Sporomusa silvacetica* DG-1 | NZ_CP155573_1510750-1551490 | phage3_attP | TGGTCACGCATTTGGTAACG/<br>AGGCCTCGCAAAAATTCAGT | 53 | 310 |
